# XFG-directed COVID-19 mRNA vaccination boosts serum neutralization of all currently dominant SARS-CoV-2 variants

**DOI:** 10.64898/2026.12.17.774859

**Authors:** Andrew K. Silva, Kristin Daniel, Hsiang Hong, Chien-Yu Huang, Hiroshi Mohri, Michael T. Yin, Yicheng Guo, David D. Ho, Ian A. Mellis

## Abstract

In August 2026, the U.S. Food and Drug Administration approved updated mRNA COVID-19 vaccines targeting the XFG strain of SARS-CoV-2, the sublineage that was most dominant several months prior (XFG MV). However, current reported human infections are now explained by a dynamic mixture of dominant SARS-CoV-2 variants, including XFG subvariants ST.1, SW.2.1, and TA.1; NB.1.8.1 sublineages, most notably PQ.16.1.1; the XFJ-derived subvariant RW.1.1; and the saltatory JN.1 subvariant PJ.2.1; all competing against earlier variants, including the highly divergent BA.3.2.2. It is essential to understand the extent to which XFG MVs boost immune responses against all currently dominant variants. Since immune imprinting shapes variant-specific immune responses against SARS-CoV-2, it is also important to determine how effectively XFG MVs mitigate ancestral imprinting. Here, we measured XFG-MV-elicited neutralizing titers against all dominant circulating variants and historical variants, using serum samples collected from 17 adults in the United States. We found that XFG MV boosters elicited increased neutralizing titers against all tested variants, with substantial on-target boosts against all tested XFG subvariants and other JN.1 subvariants (fold-change range [7.7x, 15.3x], post-boost geometric mean titer (GMT) range [3,887, 12,385]) and more modestly against BA.3.2.2 (fold-change 2.8x, post-boost GMT 893). We observed limited back-boosting against the ancestral strain, suggesting that XFG MVs mitigate ancestral immune imprinting. Altogether, our findings show that a XFG MV booster elicits increased neutralizing antibodies against all currently circulating dominant SARS-CoV-2 variants.

## Main Text

Continued evolution of the SARS-CoV-2 spike has contributed to repeated evasion of pre-existing human immunity by successive viral variants. The emergence of progressively more immune-evasive variants has necessitated ongoing development and reevaluation of vaccine strategies against SARS-CoV-2. In early 2026, due to its high prevalence, the U.S. Food and Drug Administration (FDA) chose XFG as the recommended vaccine target strain for updated COVID-19 vaccines, and other agencies around the world, such as the World Health Organization, noted that XFG would be an acceptable alternative vaccine target strain. However, between the time of strain selection and August 2026, when the FDA approved updated XFG-directed monovalent COVID-19 mRNA vaccines (XFG MV), the prevalence of SARS-CoV-2 variants continued to change. Most recently, based on reported sequences from human samples, circulating SARS-CoV-2 is a dynamic mix of increasingly prevalent XFG subvariants ST.1, SW.2.1, and TA.1; NB.1.8.1 sublineages, most notably PQ.16.1.1; the XFJ-derived subvariant RW.1.1; and the saltatory JN.1 subvariant PJ.2.1; all competing against earlier variants, including the highly divergent BA.3.2.2 (Figures 1A, S1).

**Figure 1.**
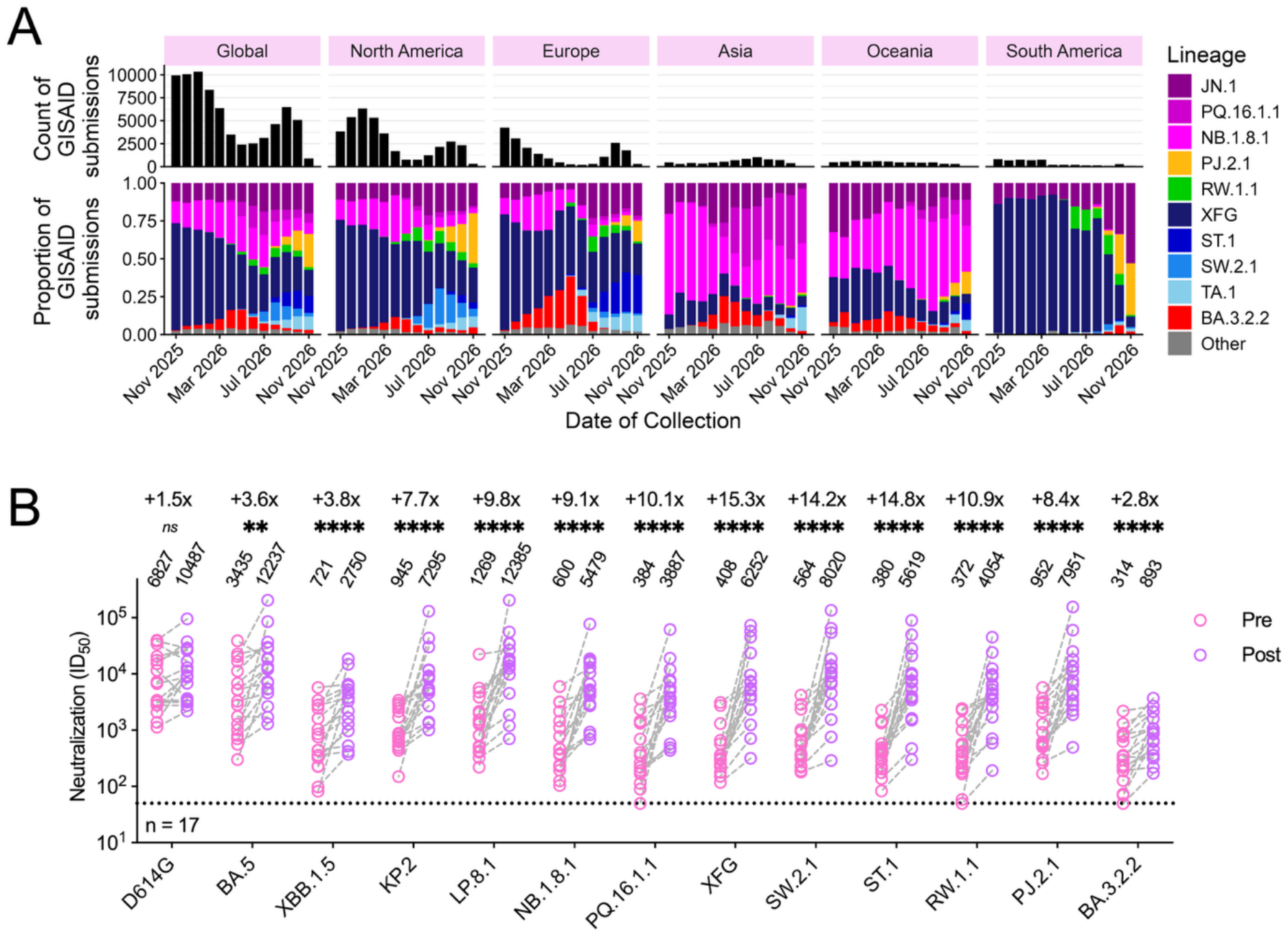
Neutralizing antibody titers against dominant SARS-CoV-2 strains are robustly boosted by monovalent XFG-directed mRNA vaccine boosters. A, In the indicated regions, total number of samples analyzed per month (top) and proportions of SARS-CoV-2 variants (bottom) collected between November 2025 and November 2026, from GISAID, see Methods. B, Serum pseudovirus-neutralizing titers (ID_50_) against the indicated variants, pre- (pink) and post-XFG-MV-booster (purple). Geometric mean titer (GMT) shown above each group. Wilcoxon matched-pairs signed rank tests were used to evaluate statistical significance of pre- and post-boost titer differences; ns = not significant; ** = p < 0.01; **** = p < 0.0001. Fold-change in GMT shown at top.

It is essential to determine whether XFG MVs elicit protective immune responses against the numerous circulating SARS-CoV-2 strains, and we and others have shown that variant-specific neutralizing antibody titers are informative correlates of protection after vaccination.^1^ Further, since immune imprinting shapes variant-specific immune responses against SARS-CoV-2, we sought to determine how effectively XFG MVs mitigate ancestral imprinting. One published study based on samples from adults in Germany and a preprint based on samples from participants in Japan have shown XFG MV boosting of titers against some variants of interest.^2,3^ However, there are no studies to date that evaluate XFG MV boosting effects against the full set of dominant variants, including ST.1, SW.2.1, TA.1, and RW.1.1, among others, and there no studies of XFG MVs in North American populations. We used pseudovirus neutralization assays to evaluate serum neutralizing antibody titers in samples from U.S.-based adults collected before and approximately four weeks after (mean 26.4 days, range [19,35]) XFG MV vaccination, against historical and currently dominant SARS-CoV-2 variants: D614G, BA.5, XBB.1.5, KP.2, LP.8.1, NB.1.8.1, PQ.16.1.1, XFG, SW.2.1, ST.1, TA.1, RW.1.1, and PJ.2.1, and BA.3.2.2 (Tables S1, S2).

Among circulating variants, titers against XFG and its subvariants were relatively low before boosting (GMT range [380, 707], Figures 1B, S2) but were robustly increased after boosting (GMT range [5619, 9552]). Pre-vaccination serum titers against PJ.2.1 (GMT = 952) were greater than XFG subvariants in the tested cohort, despite the apparent increase in prevalence of PJ.2.1 in some locations, including North America. We observed a significant increase in geometric mean titer (GMT) against XFG following vaccination (15.3-fold increase). GMTs were strongly boosted against the most prevalent XFG sublineages, as well, including SW.2.1 (14.2x), ST.1 (14.8x), and TA.1 (13.5x, Figure S2). Post-vaccination serum neutralization of other JN.1 sublineages was also strongly enhanced, including against KP.2 (7.7x), LP.8.1 (9.8X), NB.1.8.1 (9.1x), PQ.16.1.1 (10.1x), RW.1.1 (10.9x) and PJ.2.1 (8.4x). In contrast, XFG MVs led to only modest increases in neutralization of historical variants D614G (representing the ancestral strain; 1.5x), BA.5 (3.6x), and XBB.1.5 (3.8x), and of the highly divergent, more recently circulating BA.3.2.2 (2.8x).

Consistent with our prior studies and work by others, monovalent Omicron-subvariant-directed vaccines produced larger fold-changes to serum antibody neutralization for target variants (7.8x to 15.3x, Figure S3) than ancestral back-boosts (1.5x to 3.2x).^4,5^ Notably, XFG MVs yielded the lowest D614G back-boost fold-change amongst boosters we have evaluated in different cohorts to date (1.5x) and the highest target-strain-directed fold-change boosts (15.3x), suggesting that the XFG-directed monovalent mRNA vaccine formulations substantially mitigated ancestral immune imprinting.

Overall, our results demonstrate that XFG MVs elicit robust neutralizing antibody responses against all presently dominant variants and that they mitigate immune imprinting to the ancestral strain of SARS-CoV-2. For the first time, we further demonstrate that XFG MVs dramatically boost titers against all dominant circulating strains. Low pre-vaccination serum titers against XFG and its sublineage may indicate that the broader population remains at relatively higher risk of immune evasion by XFG subvariants, lending support to vaccination targeting XFG. Further studies will be needed to evaluate the durability of XFG-MV-elicited immune responses. The ongoing evolution of SARS-CoV-2 and the results presented here underscore the importance of global efforts for virus surveillance and continual updating of COVID-19 vaccines.

