## Supplementary Appendix for "XFG-directed COVID-19 mRNA vaccination boosts serum neutralization of all currently dominant SARS-CoV-2 variants"

#### Table of Contents



*Supplementary Figures and Tables* ... *2*

- Figure S1: Spike mutations of SARS-CoV-2 variants of interest ... 2
- Figure S2: XFG sublineage TA.1 is robustly neutralized by serum post-XFG MV vaccination ... 3
- Figure S3: Immune imprinting to the ancestral strain is mitigated by XFG-directed mRNA vaccination ... 4
- Table S1: Summary of clinical cohort for pre- and post-boost analysis. ... 5
- Table S2: Demographics of clinical cohort for pre- and post-boost analysis. ... 6

*Materials and methods* ... *7*

- Ethics statement ... 7
- Clinical cohort sampling ... 7
- SARS-CoV-2 prevalence analysis ... 7
- Cell lines ... 7
- SARS-CoV-2 spike plasmids and pseudovirus packaging ... 7
- Pseudovirus neutralization ... 7
- Quantification and statistical analysis ... 8

*Author Contributions* ... *8*

*Acknowledgements* ... *8*

*Declaration of Interests* ... *8*

*Supplementary References* ... *8*

### Supplementary Figures and Tables

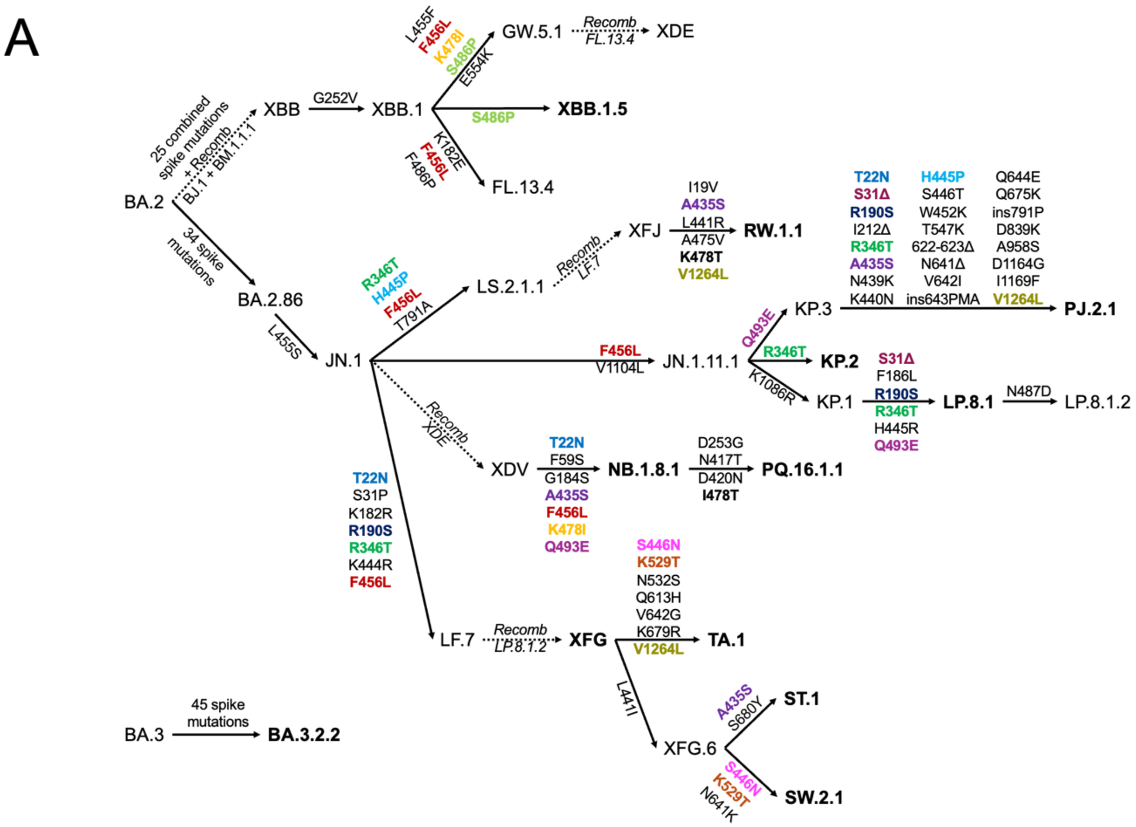


B

| | NTD | | | | | | | | | |
|---|---|---|---|---|---|---|---|---|---|---|
| **JN.1** | **I19** | **T22** | **S31** | **F59** | **K182** | **G184** | **F186** | **R190** | **I212** | **D253** |
| **KP.2** | | | | | | | | | | |
| **NB.1.8.1** | | N | | S | | S | | | | |
| **PQ.16.1.1** | | N | | S | | S | | | | G |
| **LP.8.1** | | | Δ | | | | L | S | | |
| **PJ.2.1** | | N | Δ | | | | | S | Δ | |
| **RW.1.1** | V | N | P | | R | | | S | | |
| **XFG** | | N | P | | R | | | S | | |
| **TA.1** | | N | P | | R | | | S | | |
| **SW.2.1** | | N | P | | R | | | S | | |
| **ST.1** | | N | P | | R | | | S | | |

| | RBD | | | | | | | | | | | | | | | | | |
|---|---|---|---|---|---|---|---|---|---|---|---|---|---|---|---|---|---|---|
| **JN.1** | **R346** | **N417** | **D420** | **A435** | **N439** | **K440** | **L441** | **K444** | **H445** | **S446** | **W452** | **F456** | **A475** | **K478** | **N487** | **Q493** | **K529** | **N532** |
| **KP.2** | T | | | | | | | | | | | L | | | | | | |
| **NB.1.8.1** | | | | S | | | | | | | | L | | I | | E | | |
| **PQ.16.1.1** | | T | N | S | | | | | | | | L | | T | | E | | |
| **LP.8.1** | T | | | | | | | | R | | | L | | | | E | | |
| **PJ.2.1** | T | | | S | K | N | | | P | T | K | L | | | | E | | |
| **RW.1.1** | T | | | S | | | R | | P | | | L | V | T | | | | |
| **XFG** | T | | | | | | | R | R | | | L | | | D | E | | |
| **TA.1** | T | | | | | | | R | R | N | | L | | | D | E | T | S |
| **SW.2.1** | T | | | | | | I | R | R | N | | L | | | D | E | T | |
| **ST.1** | T | | | S | | | I | R | R | | | L | | | D | E | | |

| | SD1 | | | | | | | | | | | |
|---|---|---|---|---|---|---|---|---|---|---|---|---|
| **JN.1** | **T547** | **T572** | **Q613** | **V622** | **A623** | **N641** | **V642** | | **Q644** | **Q675** | **K679** | **S680** |
| **KP.2** | | | | | | | | | | | | |
| **NB.1.8.1** | | | | | | | | | | | | |
| **PQ.16.1.1** | | | | | | | | | | | | |
| **LP.8.1** | | | | | | | | | | | | |
| **PJ.2.1** | K | | | Δ | Δ | Δ | I | ins643PMA | E | K | | |
| **RW.1.1** | | | | | | | | | | | | |
| **XFG** | | I | | | | | | | | | | |
| **TA.1** | | I | H | | | | G | | | | R | |
| **SW.2.1** | | I | | | | K | | | | | | |
| **ST.1** | | I | | | | | | | | | | Y |

| | S2 | | | | | | | | |
|---|---|---|---|---|---|---|---|---|---|
| **JN.1** | **T791** | | **D839** | **A958** | **K1086** | **V1104** | **D1146** | **I1169** | **V1264** |
| **KP.2** | | | | | | L | | | |
| **NB.1.8.1** | | | | | | | | | |
| **PQ.16.1.1** | | | | | | | | | |
| **LP.8.1** | | | | | R | L | | | |
| **PJ.2.1** | | ins791P | K | S | | L | G | F | (L) |
| **RW.1.1** | A | | | | | | | | (L) |
| **XFG** | | | | | | | | | |
| **TA.1** | | | | | | | | | (L) |
| **SW.2.1** | | | | | | | | | |
| **ST.1** | | | | | | | | | |

**Figure S1: Spike mutations of SARS-CoV-2 variants of interest**

A, Spike mutations are displayed for variants included in this study, as well as additional intermediate variants of interest. Mutations were color-coded when arising on distinct lineages. B, Also shown are mutation profiles for JN.1-derived subvariants. Δ = deletion; ins = insertion.

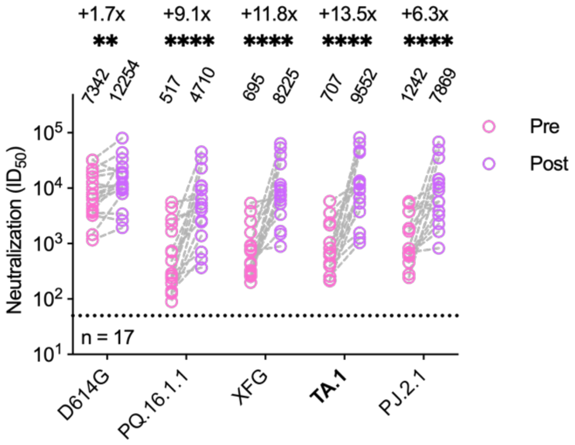


**Figure S2: XFG sublineage TA.1 is robustly neutralized by serum post-XFG MV vaccination**

Replicate serum pseudovirus-neutralizing titers ($ID_{50}$) against the indicated variants, pre- (pink) and post-XFG-MV-booster (purple). Geometric mean titer (GMT) shown above each group. Wilcoxon matched-pairs signed rank tests were used to evaluate statistical significance of pre- and post-boost titer differences; ns = not significant; ** = $p < 0.01$; **** = $p < 0.0001$. Fold-change in GMT shown at top.

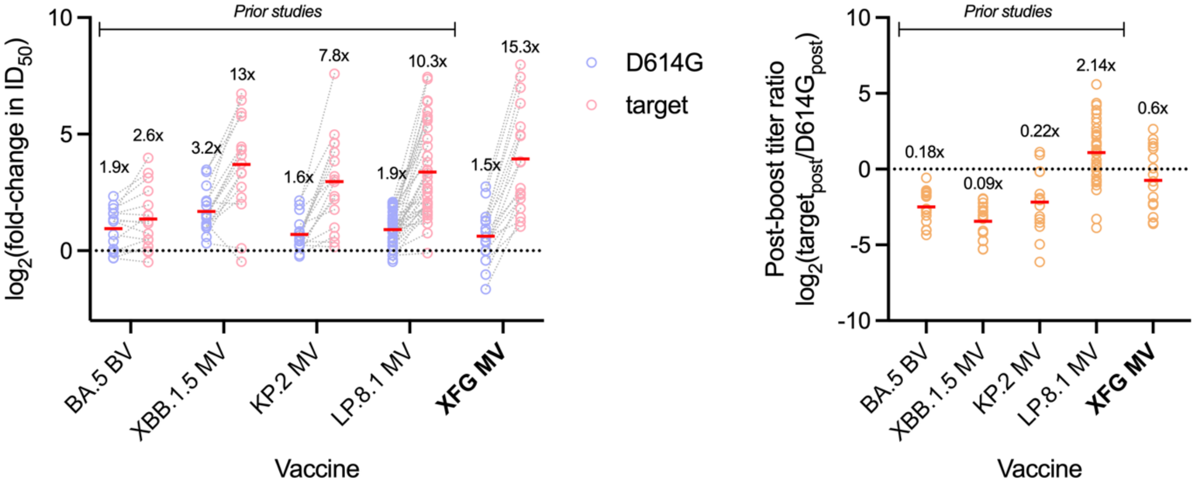


**Figure S3: Immune imprinting to the ancestral strain is mitigated by XFG-directed mRNA vaccination**

A, $Log_2$ fold-changes in $ID_{50}$ for D614G (blue) and vaccine targets (red) as measured in pseudovirus neutralization assays. Red lines indicate mean $log_2$ fold-change in $ID_{50}$ before and after vaccine boosts and fold-changes of GMTs are included above each comparison. B, $Log_2$ ratios of target vs. ancestral post-boost titers are also shown. Red lines reflect the fold-difference in GMTs for targets against D614G, as included above each comparison.

| | | No. / mean | % / range |
|---|---|---|---|
| **Total** | | 17 | -- |
| **Female** | | 8 | 47% |
| **Male** | | 9 | 53% |
| **Age** | | 36.3 | [21,70] |
| **No. Vaccines** | All | 6.2 | [4,10] |
| | WT | 2.9 | [2,4] |
| | BA.5 BV | 0.7 | [0,1] |
| | XBB.1.5 MV | 0.5 | [0,1] |
| | KP.2 MV | 0.6 | [0,2] |
| | LP.8.1 MV | 0.5 | [0,1] |
| | XFG MV | 1 | [1,1] |
| **Sera days post-infection (pre)** | | 1123.6 | [289,1752] |
| **Sera days post-infection (post)** | | 1158.6 | [328,1779] |
| **Sera days pre-XFG MV** | | 10.1 | [0,45] |
| **Sera days post-XFG MV** | | 26.4 | [19,35] |

**Table S1: Summary of clinical cohort for pre- and post-boost analysis.**

No. = number; WT = wild type; MV = monovalent vaccine; BV = bivalent vaccine.

| ID | Age (yr) | Sex | Race | No. vax | No. WT vax | No. BA.5 BV vax | No. XBB.1.5 vax | No. KP.2 vax | No. LP.8.1 vax | No. XFG vax | Sera days post most recent infect. (pre) | Sera days post most recent infect. (post) | Sera days pre-XFG MV | Sera days post-XFG MV | Vaccine history |
|---|---|---|---|---|---|---|---|---|---|---|---|---|---|---|---|
| CPIC 767 | 21 | M | Asian | 5 | 3 | 0 | 0 | 1 | 0 | 1 | 951 | 970 | 0 | 19 | WT-P/WT-P/WT-P/KP2-P/XFG-M |
| CPIC 822 | 23 | M | Asian | 5 | 3 | 0 | 0 | 0 | 1 | 1 | 1401 | 1434 | 1 | 32 | WT-P/WT-P/WT-P/LP81-P/XFG-P |
| CPIC 813 | 25 | F | Caucasian | 4 | 2 | 0 | 0 | 0 | 1 | 1 | NA | NA | 2 | 30 | WT-P/WT-P/LP81-M/XFG-P |
| CPIC 542 | 70 | M | Caucasian | 10 | 4 | 1 | 1 | 2 | 1 | 1 | NA | NA | 45 | 25 | WT-P/WT-P/WT-P/WT-M/BV-P/XBB-M/KP2-M/KP2-U/LP81-M/XFG-MN |
| CPIC 818 | 27 | F | Caucasian | 8 | 3 | 1 | 1 | 1 | 1 | 1 | 818 | 846 | 0 | 28 | WT-P/WT-P/WT-M/BV-M/XBB-M/KP2-M/LP81-P/XFG-M |
| CPIC 826 | 26 | M | Asian | 5 | 2 | 1 | 1 | 0 | 0 | 1 | 1723 | 1759 | 11 | 25 | WT-P/WT-P/BV-P/XBB-P/XFG-MN |
| CPIC 824 | 38 | M | Caucasian | 8 | 3 | 1 | 1 | 1 | 1 | 1 | NA | NA | 0 | 26 | WT-M/WT-M/WT-M/BV-M/XBB-M/KP2-M/LP81-M/XFG-M |
| CPIC 814 | 31 | F | Caucasian | 8 | 3 | 1 | 1 | 2 | 0 | 1 | 1621 | 1661 | 12 | 28 | WT-P/WT-P/WT-P/BV-P/XBB-P/KP2-P/KP2-P/XFG-M |
| CPIC 817 | 39 | M | Asian | 4 | 2 | 1 | 0 | 0 | 0 | 1 | 1752 | 1779 | 6 | 21 | WT-M/WT-M/BV-P/XFG-P |
| CPIC 815 | 44 | F | Caucasian | 7 | 3 | 1 | 1 | 0 | 1 | 1 | 850 | 877 | 0 | 27 | WT-M/WT-M/WT-M/BV-P/XBB-P/LP81-M/XFG-MN |
| CPIC 816 | 29 | F | Asian | 8 | 3 | 1 | 1 | 1 | 1 | 1 | 1006 | 1041 | 0 | 35 | WT-M/WT-M/WT-M/BV-M/XBB-P/KP2-M/LP81-P/XFG-MN |
| CPIC 819 | 27 | F | Caucasian | 8 | 3 | 1 | 1 | 1 | 1 | 1 | 1584 | 1619 | 7 | 28 | WT-P/WT-P/WT-P/BV-P/XBB-M/KP2-P/LP81-M/XFG-P |
| CPIC 820 | 50 | M | Asian | 5 | 4 | 0 | 0 | 0 | 0 | 1 | 289 | 328 | 4 | 35 | WT-P/WT-P/WT-P/WT-P/XFG-P |
| CPIC 823 | 67 | M | Asian | 6 | 3 | 1 | 0 | 0 | 1 | 1 | NA | NA | 14 | 21 | WT-P/WT-P/WT-J/BV-P/LP81-M/XFG-M |
| CPIC 821 | 42 | F | Caucasian | 5 | 3 | 1 | 0 | 0 | 0 | 1 | 606 | 671 | 42 | 23 | WT-M/WT-M/WT-M/BV-M/XFG-M |
| CPIC 829 | 28 | M | Caucasian | 5 | 3 | 1 | 0 | 0 | 0 | 1 | 882 | 918 | 11 | 25 | WT-P/WT-P/WT-P/BV-P/XFG-M |
| CPIC 828 | 30 | F | Asian | 5 | 3 | 0 | 0 | 1 | 0 | 1 | NA | NA | 16 | 21 | WT-M/WT-M/WT-P/KP2-M/XFG-M |

**Table S2: Demographics of clinical cohort for pre- and post-boost analysis.**

Vaccine formulations were denoted by WT = wild type; BA.5 bivalent = BV; XBB.1.5 monovalent = XBB; KP.2 monovalent = KP2; LP.8.1 monovalent = LP81; XFG monovalent = XFG. Vaccine manufacturers were denoted by Pfizer = P; Moderna Spikevax = M; Moderna mNexspike = MN; U = unknown. Yr = years; M = male; F = female; No. = number; infect. = infection; vax = vaccine.

### Materials and methods

#### Ethics statement

Serum samples were collected as part of the C-PIC study at Columbia University. Specimens were obtained following formal written informed consent in adherence to the protocols approved by the Institutional Review Board of Columbia University (protocol AAAS9722).

#### Clinical cohort sampling

Blood samples were collected from individuals who planned to receive the XFG-directed monovalent vaccine booster (XFG MV) approximately two weeks prior to and one month following administration of the vaccine. The clinical cohort comprised 17 participants, 8 of whom were female (47%). The average age of participants was 36.3 (range [21,70]). Additional cohort information, including vaccination histories and sampling timelines, are reported in Tables S1-S2. Sera was isolated from each blood sample and evaluated for unreported SARS-CoV-2 infection using anti-nucleoprotein (NP) ELISA prior to usage in neutralization assays.

#### SARS-CoV-2 prevalence analysis

COVID-19 human sample sequencing metadata was downloaded from GISAID, including entries with collection dates between November 2025 and 2026 and excluding low-coverage accessions. Variants failing to meet 15% global prevalence for any one month within the selected timeframe were assigned to their parental lineage, except for variants of interest included in this study, according to Pango definitions (changeset afc11da). Parent lineages failing to meet 1% global prevalence during the examined timeframe were assigned to “Other” for the purpose of plotting all available data.

#### Cell lines

HEK293T (ATCC, CRL-3216) and Vero-E6 (ATCC, CRL-1586) cells were passaged in Dulbecco’s Modified Eagle’s Medium (DMEM) containing 10% heat-inactivated fetal bovine serum (FBS) and 1% penicillin-streptomycin (PS) under 5% $CO_2$ at 37°C.

#### SARS-CoV-2 spike plasmids and pseudovirus packaging

The spike constructs of D614G, BA.5, XBB.1.5, KP.2, LP.8.1, NB.1.8.1, RW.1.1, BA.3.2.2, and XFG were previously generated.[1–3] Constructs for PJ.2.1, PQ.16.1.1, SW.2.1, ST.1, and TA.1 were generated using previously reported methods.[4] All constructs were confirmed by whole-plasmid sequencing prior to vesicular stomatis virus (VSV)-based pseudovirus production. VSV-based SARS-CoV-2 variant pseudoviruses were produced in accordance with previously established protocols[5]

#### Pseudovirus neutralization

Pseudoviruses were titrated using Vero-E6 cells prior to each neutralization assay replicate, which were performed using previously established protocols[6] The serum dilution inhibiting 50% of virus entry ($ID_{50}$) was calculated using five-parameter dose-response curve fitting using R package drda_v2.1.0 in R_v4.5.3.[7]

#### Quantification and statistical analysis

$ID_{50}$ values at or below the limit of detection (LOD) for neutralization assays were assigned to the lowest detectable value of 50 for the purpose of calculating the geometric mean $ID_{50}$ titer (GMT) for each experimental group. Wilcoxon matched-pairs signed rank tests were used to evaluate statistical significance in pre- and post-boost titers.

#### Author Contributions

The study was conceptualized by I.A.M. Experiments were conducted and results analyzed by A.K.S., K.D., H.H., C.Y.H., Y.G., and I.A.M. Samples were collected by H.M., M.T.Y., and I.A.M. The manuscript was written by A.K.S., K.D., H.H., D.D.H., and I.A.M. All contributing authors have reviewed and approved the manuscript.

#### Acknowledgements


We thank Jayesh G. Shah, Lawrence J. Purpura, and Meredith McNairy for conducting the C-PIC study (Columbia). We thank the study participants and all who share data on GISAID. We thank Roger and David Wu as well as Mark Kingdon and Anla Cheng for their support. We acknowledge support for this study from Columbia University startup funding and a Louis V. Gerstner, Jr. Scholar Award to I.A.M., K08AI196255 salary support to I.A.M., K24AI155230 to M.T.Y., and Columbia University startup funding to Y.G.


#### Declaration of Interests

D.D.H. co-founded TaiMed Biologics and RenBio, and he serves as a consultant for Brii Biosciences and is a board director at Vicarious Surgical.
